# Interfacial contacts and scores in iterative pocket-directed peptide design with AstroPep

**DOI:** 10.64898/2026.12.16.774492

**Authors:** Xiaowei Ma, Tianke Wang, Zhiyang Deng, Huijian Zhao, Yue Lian, Ying He, Chunwang Li

## Abstract

Generative models can propose peptide sequences and structures for a chosen pocket on a protein surface. The scores used to rank these designs often summarize interactions across the entire protein–peptide interface. When a score improves between design rounds, it can be difficult to tell whether the peptide has gained contacts within the intended pocket or shifted to a different site.

We examined 1,600 models from two rounds of peptide design with AstroPep across eight target–epitope systems. In the seven systems with traceable design histories, the set of fixed peptide positions changed after redocking in all 122 usable poses. In three of eight systems, the second-round model with the highest composite score made no contact with the target site. Median Rosetta separation energy and its area-normalized counterpart both fell in two systems (28SD and 9WRI). When each distinct sequence received equal weight, both measures fell only for human CtBP2 (9WRI). Models meeting all four prediction confidence thresholds were obtained only in 28SD.

In a selected CtBP2 lineage, the peptide backbone shifted most at the N-terminus. The largest decrease in the local interaction score (6.07 Rosetta energy units) occurred at position 5, where the parent and descendant Cα atoms were only 0.27 Å apart. All 11 models of the descendant sequence had lower scores at position 5 than both parent models, but only four also had lower separation energies than both. Local scores and contact patterns reveal changes that overall scores can obscure. Their effects on binding affinity require experimental testing.

## 1 Introduction

A peptide can bind along the edge of a protein pocket in several orientations. Two poses may bring different peptide atoms into contact with the same receptor residues. Even a small shift can preserve backbone contacts while changing the interaction partners of individual side chains. These distinctions matter when the aim is to design a peptide that recognizes a particular site.

Current computational methods address different parts of this problem. RFdiffusion generates backbones around local structural motifs, ProteinMPNN designs sequences for a given backbone, and AlphaFold 3 (AF3) predicts protein–peptide complex structures [1–3]. Side-chain interaction fields and backbone docking provide spatial constraints [4]. Structure prediction can guide binder design [5], and the Rosetta all-atom energy function provides a common basis for scoring candidate interfaces [6]. Generative models can also propose peptide sequences and conformations directly [7–9]. Structural comparisons in PepFlow illustrate how the path of a peptide backbone relates to the positions of its side chains on the receptor surface [10].

Redocking a previously selected backbone links each second-round design to a first-round parent. Comparing the parent and descendant reveals which contacts changed. Other models of the same sequences show how consistently those changes appear across predictions. Repeated sampling also complicates comparisons across rounds because a few sequences can account for many models.

We asked which peptide positions remained fixed after redocking and whether second-round designs combined favorable interface scores with contacts at the intended site. We compared two design rounds across eight systems and examined one lineage in detail for human C-terminal binding protein 2 (CtBP2). For this lineage, we compared backbone displacements with changes in the bound-state score at each peptide position.

## 2 Materials and methods

### 2.1 Pocket definition and two rounds of design

Each target–epitope system comprised a receptor structure and a prespecified epitope. We retained the project identifiers for all eight systems (Table 1). Systems 36HB-1 and 36HB-2 represent two epitopes on the same receptor. We refer to the residues defining the target epitope as prespecified receptor sites and to the positions constrained during backbone generation as fixed peptide positions.

**Table 1.** Sampling, sequence diversity, and contacts with prespecified receptor sites (R1 / R2)

| **System** | **AF3 samples** | **Distinct sequences** | **Met all four thresholds<sup>1</sup>** | **Median sites contacted<sup>2</sup>** | **Models with no contacts<sup>2</sup>** |
|---|---|---|---|---|---|
| 28SD | 70,560 / 2,880 | 57 / 37 | 100 / 100 | 2.0 / 2.0 | 21 / 22 |
| 36HB-1 | 52,200 / 3,200 | 24 / 24 | 0 / 0 | 4.0 / 3.0 | 4 / 19 |
| 36HB-2 | 53,280 / 2,560 | 43 / 23 | 0 / 0 | 2.0 / 1.5 | 36 / 40 |
| 9HKT | 71,520 / 5,760 | 10 / 24 | 0 / 0 | 7.0 / 5.0 | 0 / 5 |
| 9LCK | 77,760 / 1,320 | 1 / 20 | 0 / 0 | 0.0 / 0.0 | 75 / 55 |
| 9LP4 | 101,680 / 4,800 | 24 / 16 | 0 / 0 | 0.0 / 0.0 | 100 / 100 |
| 9WRI | 92,880 / 2,400 | 25 / 14 | 0 / 0 | 11.0 / 13.0 | 14 / 2 |
| 9Y0P | 103,680 / 2,240 | 47 / 28 | 0 / 0 | 4.0 / 5.0 | 5 / 3 |

**<sup>1</sup>** Number of the 100 models retained per round that met all four thresholds. **<sup>2</sup>** Counts refer to prespecified receptor sites contacted by each model within 4.5 Å. Models with zero contacts may still contact other regions of the receptor.

In round 1 (R1), RIFgen constructed a local field of side-chain interactions, and RIFDock placed initial backbones in the target region. We selected local motifs from the docked poses. RFdiffusion then generated the surrounding backbone, and ProteinMPNN designed the sequence at the remaining positions. After AF3 structure prediction and interface evaluation, we extracted the peptides from the selected complexes and redocked their backbones to the same receptor. In round 2 (R2), we updated the fixed peptide positions based on the new poses, generated new backbones and sequences, and repeated structure prediction and scoring (Figure 1).

**Figure 1.**
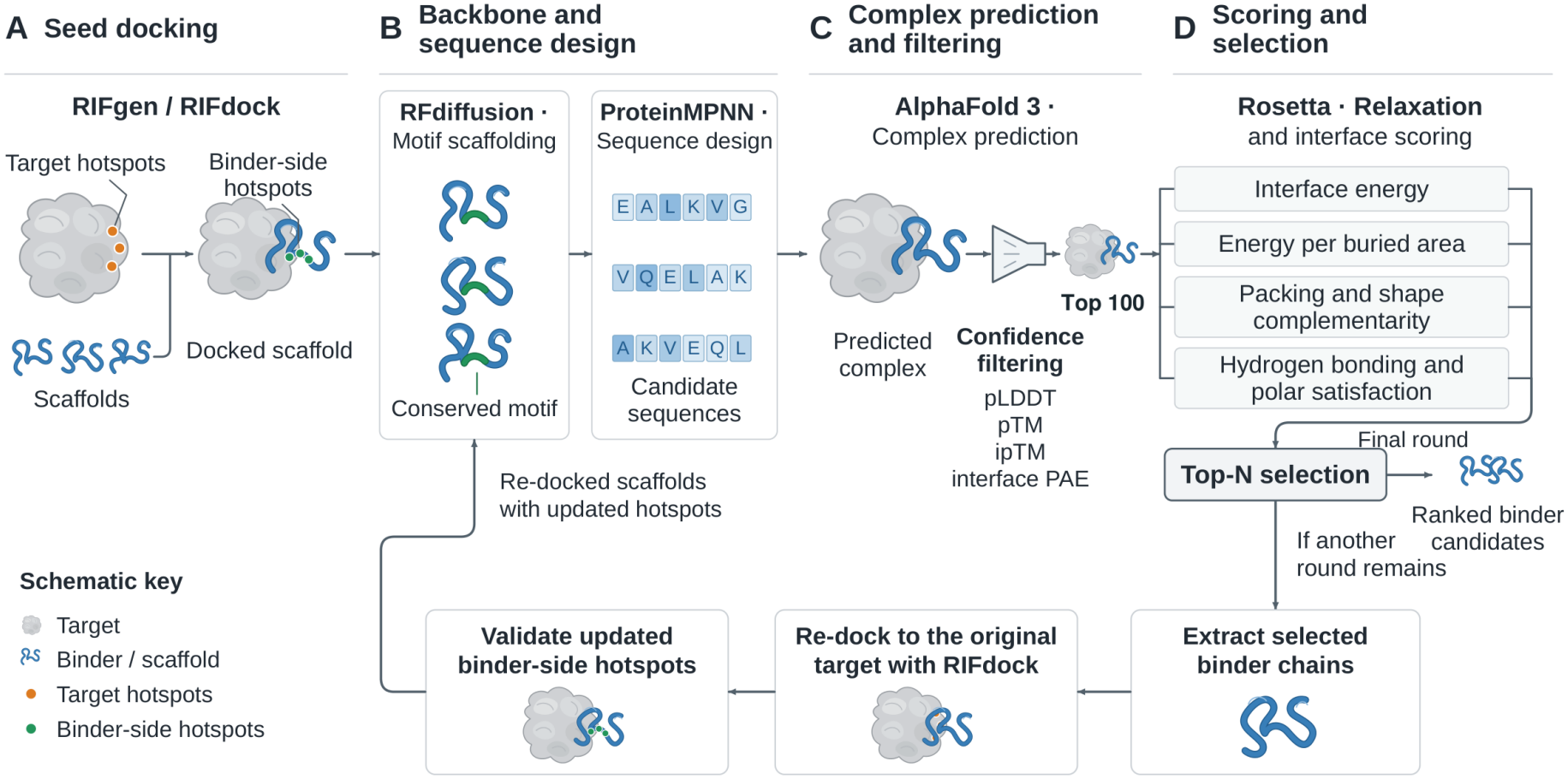
Backbone reuse and redocking. Panels A–D show initial docking, backbone and sequence design, complex prediction and screening, and interface scoring and ranking, respectively. Orange marks prespecified receptor sites and green marks peptide hotspots. The lower loop returns selected R1 backbones to the docking step. For the top-N selection step, we retained 100 ranked models per system per round.

### 2.2 AF3 confidence thresholds and model selection

We retained 100 predicted models per system per round. The confidence thresholds were mean all-atom pLDDT/100 ≥ 0.80 for the complex, predicted TM-score (pTM) ≥ 0.55, interface predicted TM-score (ipTM) ≥ 0.50, and cross-chain predicted aligned error (PAE) ≤ 10.85 Å. We averaged PAE in both directions over all peptide–receptor token pairs, including those far from the interface. Dividing by 31 Å gave a normalized threshold of 0.35.

We removed models iteratively until 100 remained, dropping those that ranked lowest on a metric for which they failed to meet the threshold. If more than 100 models met all four thresholds, we retained the 100 with the lowest sum of ranks across the four metrics. We counted samples meeting all four thresholds separately from models retained after ranking. A given sequence could have multiple samples from one or more random seeds.

### 2.3 Changes in fixed positions between rounds

For each parent selected for redocking, we recorded three sets of peptide positions. F_1_ contained the positions fixed in R1. H contained the hotspots sampled after R1 scoring, with weights based on per-residue energies. F_2_ contained the positions fixed in R2 for each redocked pose. We matched positions by index regardless of amino acid identity. The Jaccard distance between sets X and Y was 1 − |X ∩ Y| / |X ∪ Y|.

We compared F_1_ with F_2_ to assess changes in design constraints and H with F_2_ to assess changes in hotspot assignments upon redocking. We first calculated the median distance across usable poses for each parent, then the median across parents with usable poses. The total parent count included parents without usable poses. Because 9HKT lacked comparable pose validation records, it contributed only to the scoring and structural analyses of all eight systems.

### 2.4 Rosetta scoring and comparison groups

We rescored all 1,600 AstroPep models from both rounds in Rosetta 2025.37 with REF2015 weights. We applied FastRelax (5 repeats) to the peptide and its 14 Å neighborhood, then evaluated the interface with InterfaceAnalyzer, repacking side chains after separation [6]. We used this common protocol to compare rounds. We traced parentage using the original selection records.

We recorded separation energy E as dG_separated in Rosetta energy units (REU). For each model, the area-normalized separation energy was E_a_ = 100E/ΔSASA, where ΔSASA is the buried interface area (Å^2^). More negative values were more favorable for both scores. We also recorded hydrophobic and polar buried areas, shape complementarity (SC), packing score (packstat), cross-chain hydrogen-bond count, and the change in the number of buried unsatisfied hydrogen bonds (Δunsat).

PepGLAD, BoltzGen, and DiffPepBuilder each contributed 500 models per system. BindCraft contributed 57 for 9LP4, 72 for 9WRI, and 50 for each remaining system. The six groups comprised 14,029 models. We used archived scores for the comparison groups. BindCraft used redesigned receptor fragments. Receptor constructs, sampling depth, and selection procedures varied across groups.

### 2.5 Units of analysis and sensitivity analyses

For each group, we took the median across models within each system. For the primary energy analysis, we averaged the eight system medians with equal weights. For other metrics, we report distributions within each system and across the eight medians. We retained the original 100 models per system per round (R1 and R2) without replacing R2 with the top 100 pooled models. We calculated differences before rounding.

To assess the effect of repeated sampling, we first calculated the median for each peptide sequence within each system and round, then took the median across distinct sequences. We also recalculated the means after excluding 9LCK. We limited the analysis to descriptive comparisons because two epitopes shared a receptor, descendants shared parents, and repeated samples were correlated.

### 2.6 Representative models and pocket contacts

Within each system, we calculated z scores for −E, −E_a_, SC, packstat, hydrogen-bond count, and −Δunsat for all 200 candidates from both rounds. We summed the z scores for SC and packstat and standardized the sum to obtain a geometry score. We repeated this for hydrogen-bond count and −Δunsat to obtain a polarity score. The composite score was the unweighted mean of these two scores and the two energy z scores. We selected the R2 model with the highest composite score. Pocket contact counts did not enter the ranking.

Chain A was the designed peptide and all other protein chains formed the receptor. We mapped prespecified receptor sites by input chain and residue order, verifying each chain sequence. A peptide–receptor residue pair counted as a contact if any two heavy atoms across the chains were ≤ 4.5 Å apart. We counted each prespecified site once and retained the archived order of identical chains without searching for permutations that maximized contacts. We rendered receptor surfaces and peptides from the original coordinates in UCSF ChimeraX 1.12 [11].

### 2.7 Selection and superposition of the 9WRI parent and descendant

PDB entry 9WRI shows human CtBP2 bound to a G9a peptide [12]. We clustered the 10 R2 models with the lowest separation energies by average linkage, using Jaccard distances between sets of contacting receptor residues. We cut the dendrogram at 0.35. From the largest cluster, we selected the lowest-energy model contacting at least 8 prespecified sites and traced its parent through the redocking records. We chose both cutoffs post hoc.

Following previous studies [13–15], we superposed the 15 prespecified receptor Cα atoms by least squares and computed peptide Cα displacements and segmental root-mean-square deviations (RMSDs) without refitting the peptide. We used the same receptor sites to align the crystal structure, mapping peptide positions 5–8 to chain C residues 887–890. We compared neighbors at position 5 and backbone atoms (N, Cα, C, O) at positions 6–8.

Each contact paired a peptide position with a receptor residue. For selected atom pairs, hydrogen-bond criteria were a donor–acceptor heavy-atom distance ≤ 3.5 Å and a donor–hydrogen–acceptor angle ≥ 120°. Either carboxylate oxygen could qualify.

The prespecified sites on CtBP2 chain B were 7, 14, 16, 20, 24, 28–33, 39, 41, 43, and 44. To match model numbering, we subtracted 28 from crystal chain A residue numbers and 11 from receptor residue numbers in the redocking files.

At each peptide position, we summed the Rosetta residue-pair scores (total column) over all receptor residues, counting each pair once with no distance cutoff. Negative changes (R2 − R1) favor R2. We compared all retained models of each selected sequence and searched the 200 models for controls differing from either sequence at only one position.

## 3 Results

### 3.1 Redocking changed which peptide positions were fixed

We selected 10 parents from each of seven systems for redocking. One of 123 poses lacked valid hotspot annotations. The remaining 122 poses came from 58 of 70 parents (82.9%). Each parent with usable poses contributed one median.

The median Jaccard distance between F_1_ and F_2_ was 0.75. All 122 poses changed the set of fixed positions, and 26 shared none with R1. Using H as the reference gave a median distance of 0.78 (Figure 2). H differed from F_1_ in 57 of 58 parents. These distances describe changes in assignments at different stages and do not directly measure pocket coverage.

**Figure 2.**
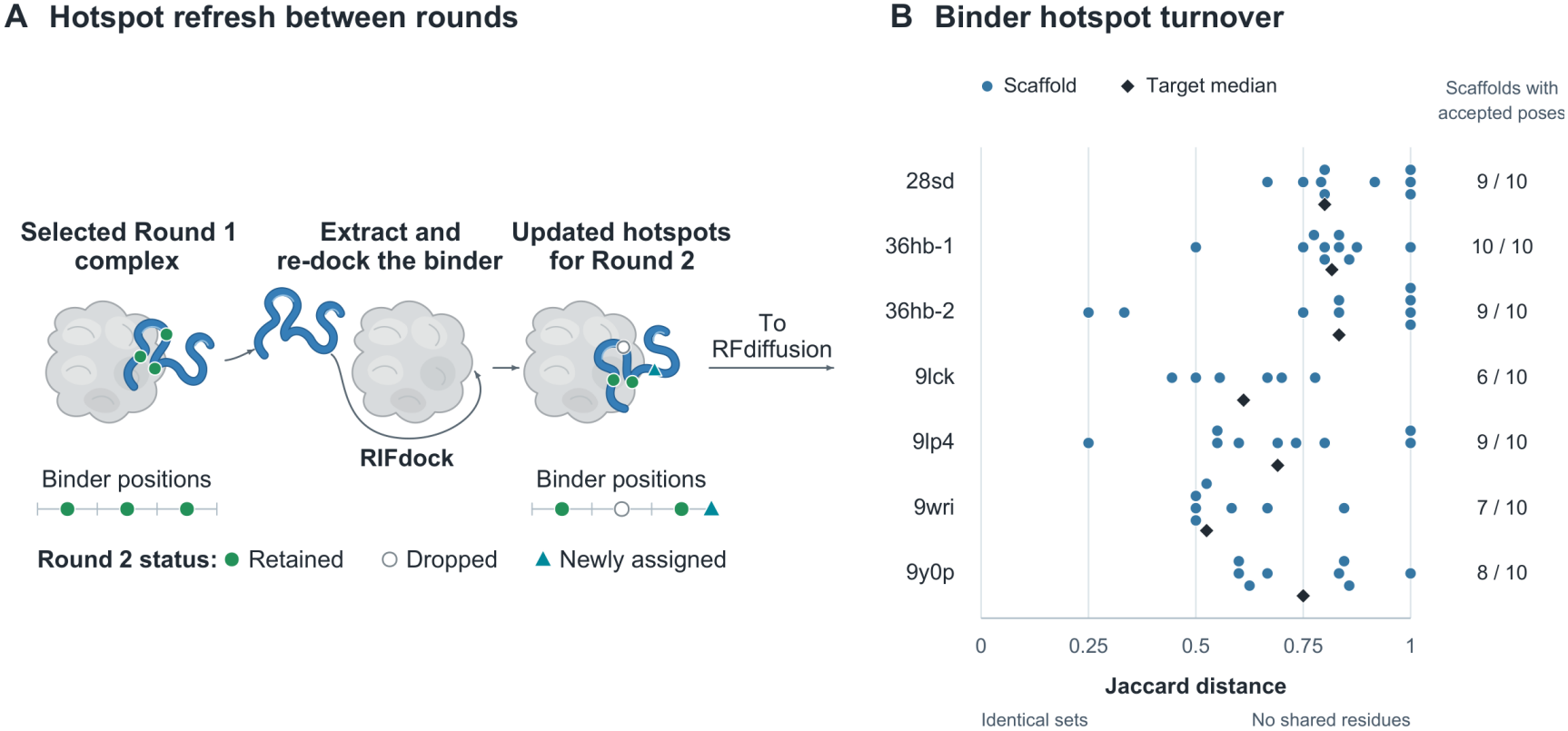
Peptide hotspots before redocking and fixed positions after redocking. (A) Schematic of retained, lost, and newly added positions. (B) Jaccard distance between H and F_2_. Each blue dot represents the median across usable poses for one parent. Diamonds mark system medians. The right column gives the number of parents with at least one usable pose.

### 3.2 Prediction confidence and candidate selection

We recorded 623,560 AF3 samples in R1 and 25,160 in R2. In 28SD, 6,073 of 70,560 samples (8.61%) in R1 and 183 of 2,880 (6.35%) in R2 met all four thresholds. All 100 models retained in each round for this system met all four criteria. No sample from the other seven systems met all four thresholds, although we retained 200 models per system across the two rounds (Table 1).

### 3.3 Area normalization changed the ranking of the six groups

With equal weighting across systems, BoltzGen had the lowest mean separation energy (−46.75 REU), followed by R1 (−44.75), R2 (−39.19), BindCraft (−33.04), DiffPepBuilder (−30.89), and PepGLAD (−22.34 REU). After area normalization, BindCraft (−3.19) and R1 (−3.15) scored lower than BoltzGen (−2.96) and R2 (−2.91 REU/100 Å^2^).

The original export assigned an area-normalized score of zero to 33 PepGLAD models and one BindCraft model with zero buried area. Figure 3 retains these values. Excluding these models yielded means of −2.22 and −3.19 REU/100 Å^2^, respectively, and left the ranking of all six groups unchanged.

**Figure 3.**
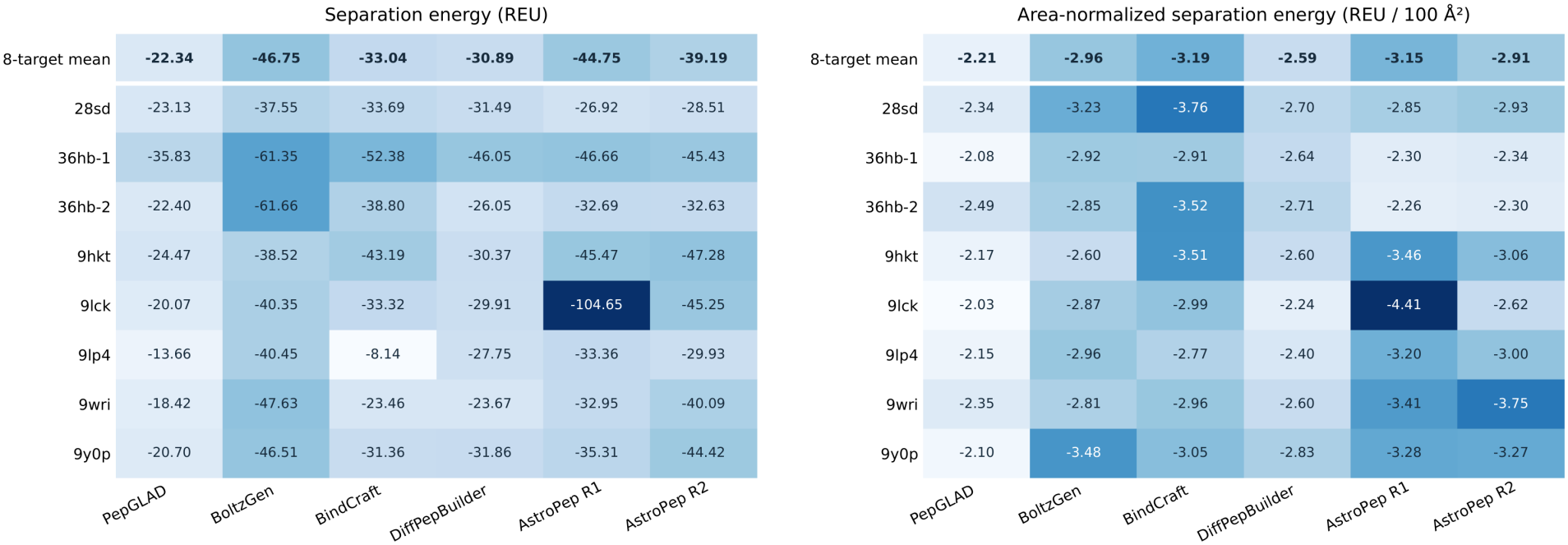
Interface energy scores for the six groups. Separation energy (REU, left) and area-normalized separation energy (REU/100 Å^2^, right) have separate color scales. Cells show medians across models for each system. The top row gives the unweighted mean of the eight system medians. AstroPep R1 and AstroPep R2 denote candidates from rounds 1 and 2, respectively.

### 3.4 Differences between rounds varied with the system and unit of analysis

From R1 to R2, mean separation energy increased by 5.56 REU and mean area-normalized separation energy by 0.24 REU/100 Å^2^. Each metric decreased in four of the eight systems. Both decreased only in 28SD and 9WRI. For both 36HB epitopes, separation energy increased and the area-normalized score decreased. The reverse held for 9HKT and 9Y0P (Table 2).

**Table 2.** Differences between rounds (R2 − R1) with equal weight per model or per distinct peptide sequence.

| **System** | **ΔE by model** | **ΔE<sub>a</sub> by model** | **ΔE by sequence** | **ΔE<sub>a</sub> by sequence** |
|---|---|---|---|---|
| 28SD | −1.59 | −0.08 | +0.633 | +0.002 |
| 36HB-1 | +1.23 | −0.04 | +1.320 | −0.034 |
| 36HB-2 | +0.07 | −0.04 | +1.277 | −0.033 |
| 9HKT | −1.81 | +0.40 | −2.902 | +0.313 |
| 9LCK | +59.41 | +1.80 | +61.738 | +1.599 |
| 9LP4 | +3.43 | +0.21 | +1.988 | +0.061 |
| 9WRI | −7.15 | −0.34 | −6.714 | −0.351 |
| 9Y0P | −9.11 | +0.02 | −10.175 | +0.065 |

ΔE is in REU and ΔE<sub>a</sub> is in REU/100 Å<sup>2</sup>. Negative values favor R2. The sequence-weighted columns show one additional decimal place to resolve differences near zero.

**Table 3.** Prespecified site contacts, interface scores, and prediction confidence for the models in Figure 7.

| **Panel** | **System** | **Peptide (N → C)** | **Sites** | **E** | **E<sub>a</sub>** | **ipTM** | **PAE (Å)** |
|---|---|---|---|---|---|---|---|
| A | 28SD | TASALALMAAVQ | 4 / 12 | −48.70 | −3.67 | 0.57 | 10.31 |
| B | 36HB-1 | MKFALKIKAPDIS | 1 / 16 | −61.43 | −3.13 | 0.26 | 22.12 |
| C | 36HB-2 | SSREMFQEALRR | 8 / 11 | −43.15 | −3.00 | 0.20 | 24.21 |
| D | 9HKT | SHIFEAAVSAS | 0 / 20 | −57.79 | −3.71 | 0.29 | 26.73 |
| E | 9LCK | SHLRLSINIPY | 0 / 22 | −161.25 | −6.54 | 0.13 | 29.63 |
| F | 9LP4 | SHALESLKHFLSH | 0 / 12 | −45.64 | −4.35 | 0.48 | 20.60 |
| G | 9WRI | ADPNLLDLSAP | 13 / 15 | −49.58 | −4.75 | 0.87 | 14.49 |
| H | 9Y0P | GETTSVSFSH | 6 / 23 | −73.99 | −4.58 | 0.58 | 10.75 |

Site counts give the number of directly contacted sites divided by the total number of prespecified receptor sites. E and E<sub>a</sub> use the units in Table 2. PAE is the mean over both directions between the peptide and receptor. Only the 28SD representative met all four confidence thresholds.

When each distinct sequence received equal weight, separation energy for 28SD rose from −30.008 to −29.375 REU and the area-normalized score rose from −2.911 to −2.909 REU/100 Å^2^. Both scores still decreased for 9WRI. All 100 R1 models for 9LCK shared a single peptide sequence and could not be treated as 100 independent designs.

The median of the eight system medians increased from 795 to 839 Å^2^ for buried hydrophobic area and from 401 to 530 Å^2^ for buried polar area (Figure 4). For 9Y0P, these areas increased by 119 and 114 Å^2^, respectively. Separation energy decreased by 9.11 REU, whereas the area-normalized score changed by only +0.02 REU/100 Å^2^.

**Figure 4.**
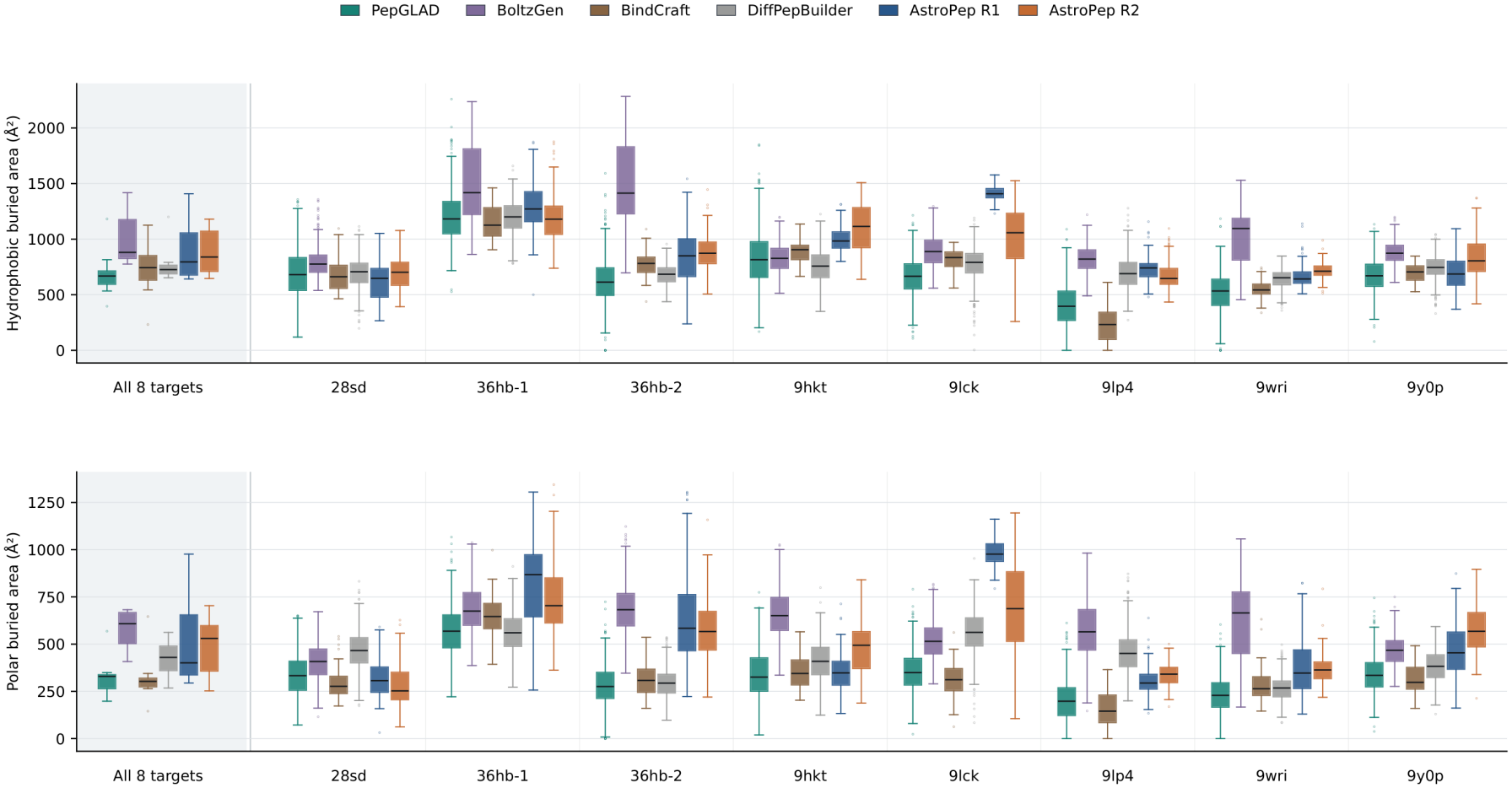
Buried hydrophobic and polar surface areas. The top and bottom rows show hydrophobic and polar areas (Å^2^), respectively. For each group, the shaded column shows the distribution of the eight system medians. Other columns show model distributions within systems. Boxes span the interquartile range, horizontal lines mark medians, and whiskers extend to the most extreme observations within 1.5 interquartile ranges of the box. Points mark observations beyond the whiskers. Figures 5 and 6 use the same conventions.

**Figure 5.**
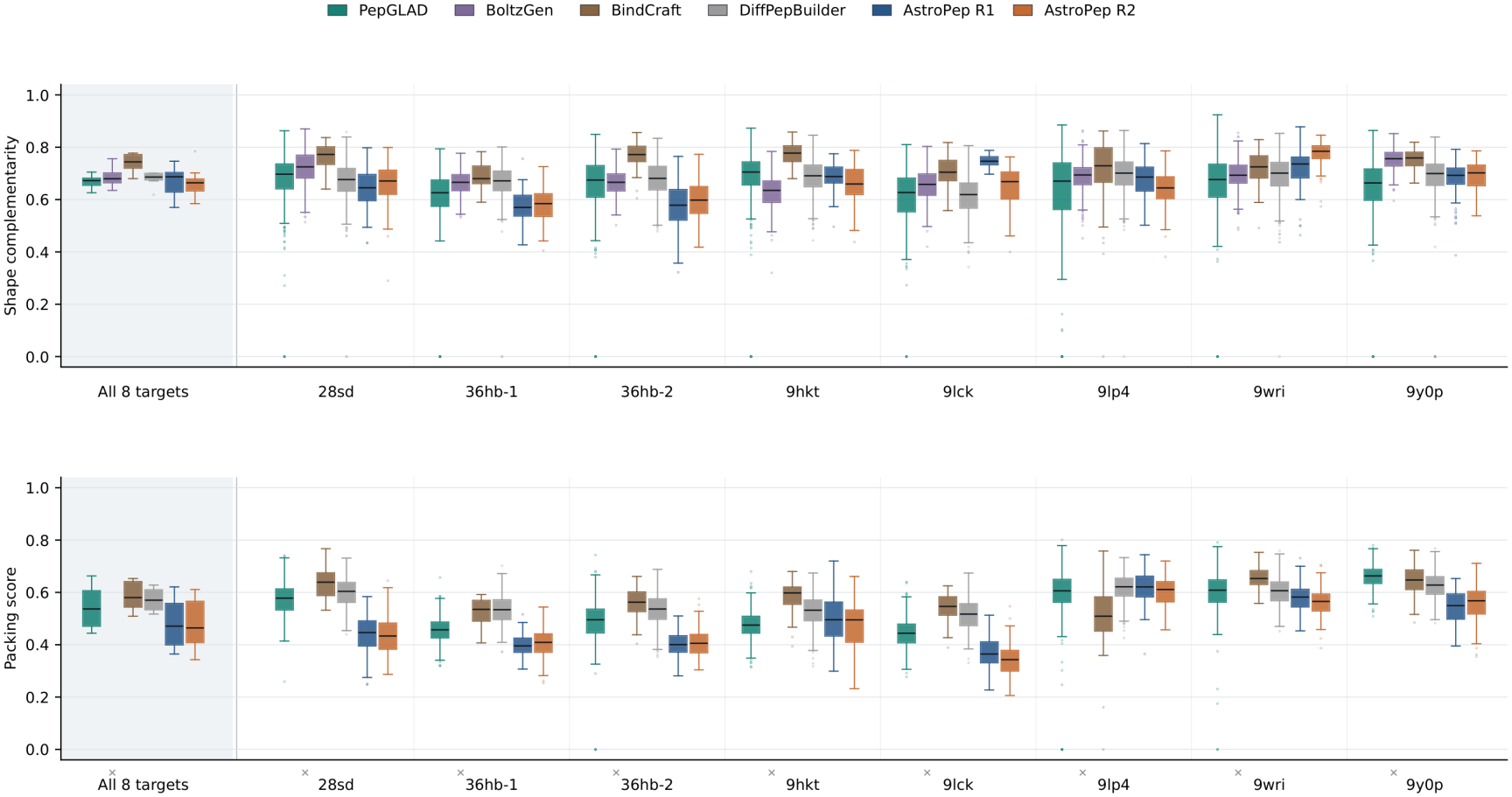
Interface shape complementarity and local packing. The top row shows SC and the bottom row shows packstat. All exported BoltzGen packstat values were zero. Crosses (×) mark these values, which we excluded from comparisons of packstat across groups.

**Figure 6.**
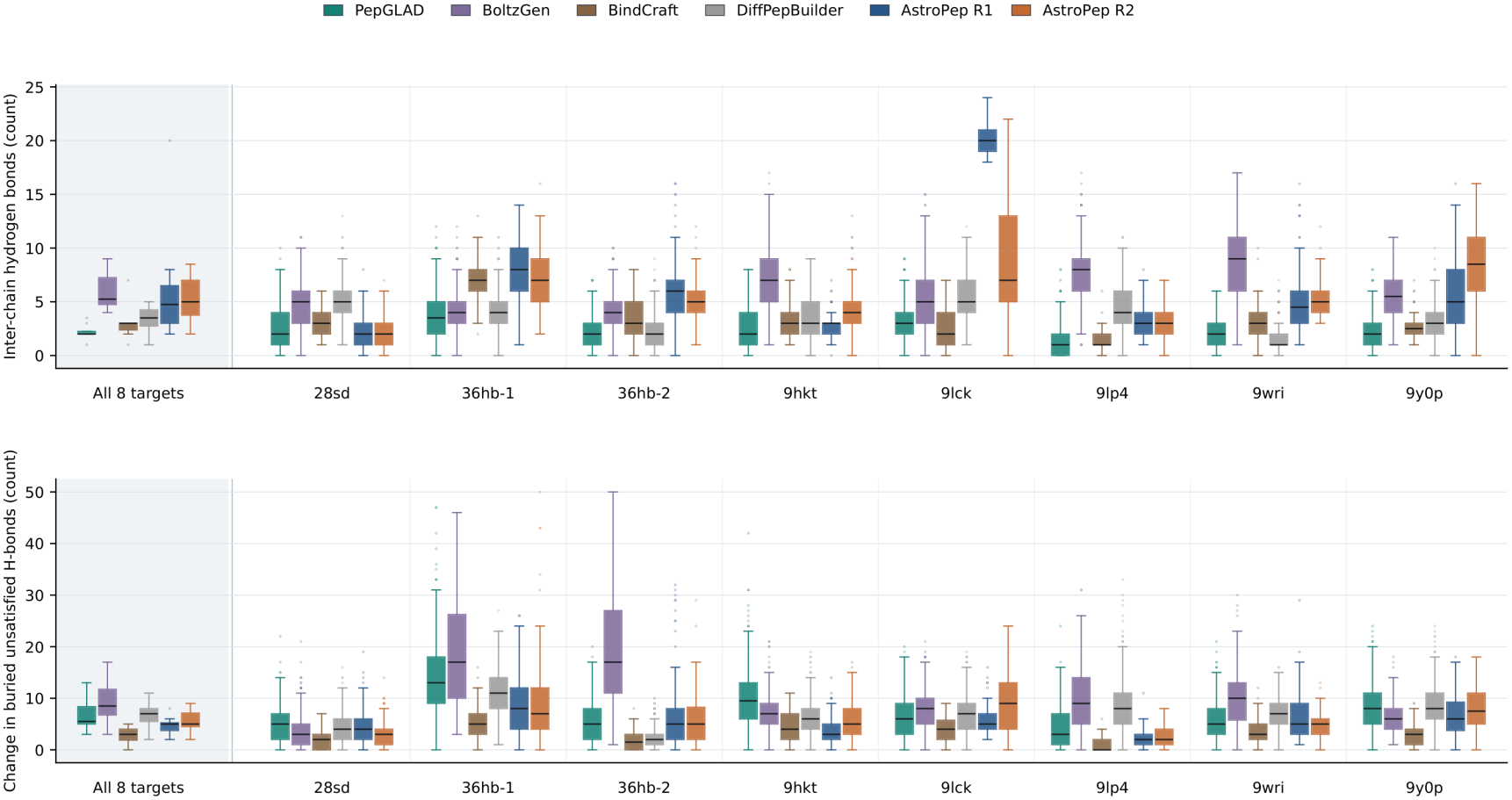
Cross-chain hydrogen bonds and buried unsatisfied hydrogen bonds. The top row shows the number of interface hydrogen bonds. The bottom row shows Δunsat, the change in the number of unsatisfied hydrogen bonds upon burial. Both measures come from Rosetta.

### 3.5 Shape complementarity, packing, and polar contacts changed in different ways

Across the eight systems, median SC decreased from 0.687 to 0.664 and median packstat from 0.471 to 0.464. In 9WRI, SC increased from 0.736 to 0.785 while packstat fell from 0.582 to 0.566. Thus, greater shape complementarity could coincide with a lower local packing score.

Across the eight systems, the median number of cross-chain hydrogen bonds rose from 4.75 to 5, and median Δunsat remained at 5. In 9Y0P, the hydrogen-bond count rose from 5 to 8.5 and Δunsat from 6 to 7.5. In 9LCK, the hydrogen-bond count fell from 20 to 7, Δunsat rose from 5 to 9, and buried area decreased by 618 Å^2^. Because we calculated medians separately for each metric, these summaries cannot isolate each factor’s contribution to the score difference.

### 3.6 Three of eight representative models made no direct contact with the target sites

Figure 7 shows the eight R2 representatives using the surface and side-chain representation of PepFlow [10]. The peptide bent within a local depression in 28SD. The two 36HB epitopes showed distinct side-chain arrangements. In 9WRI and 9Y0P, the peptides extended along the receptor surface. Each view centers on the designed peptide. We checked whether each peptide occupied the intended pocket by mapping contacts to receptor residue numbers.

**Figure 7.**
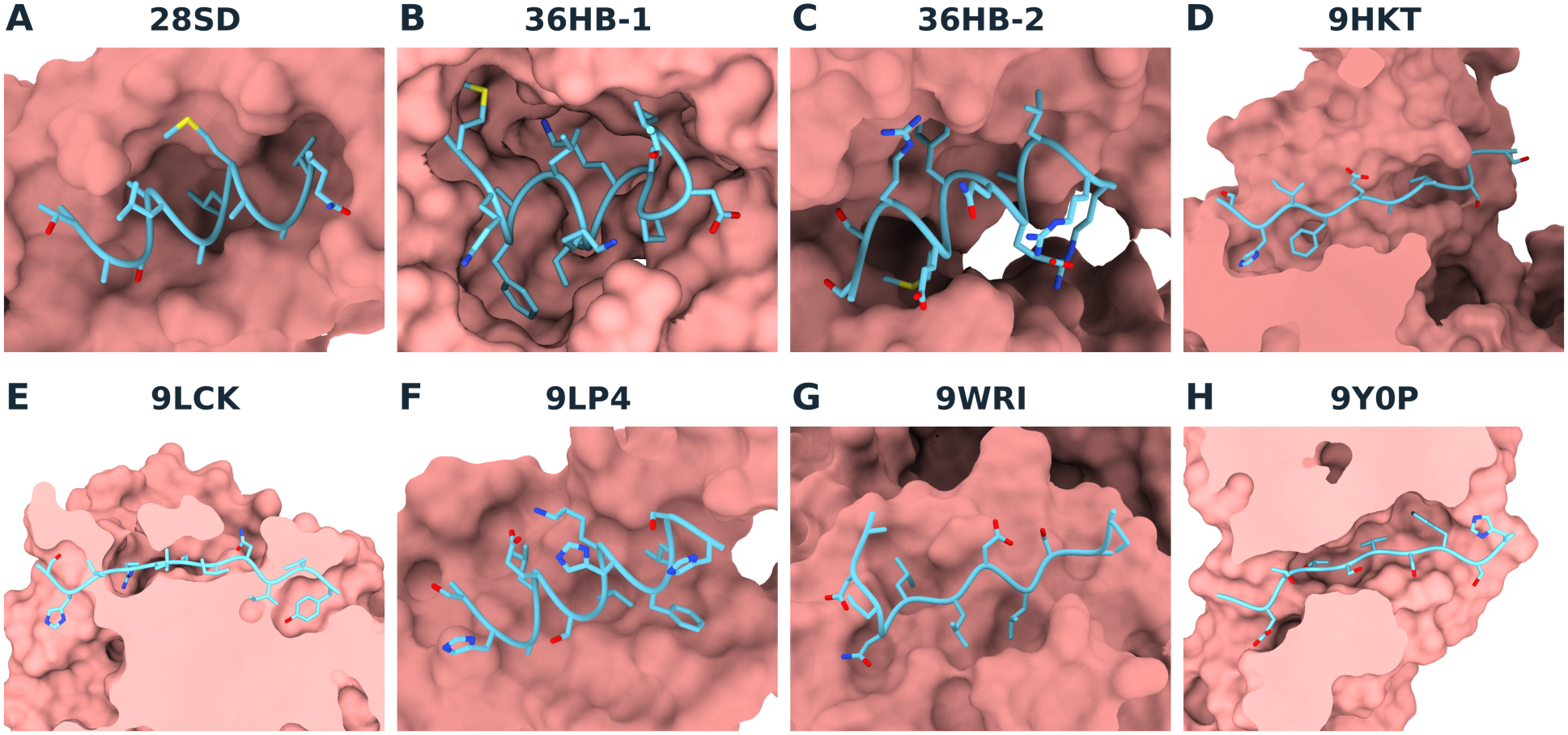
Representative structures from round 2 for the eight systems. Panels A–H show the R2 model with the highest composite score in each system. The receptor surface is pink. The peptide backbone and side-chain carbons are light blue. Nitrogen, oxygen, and sulfur are blue, red, and yellow, respectively. In D, E, and H, a front clipping plane exposes the peptide. Viewing angles and magnifications vary by panel. The peptide in G differs from the descendant traced in Figure 8.

The representative peptides in 9HKT, 9LCK, and 9LP4 were located 9.24, 23.19, and 85.98 Å from the nearest prespecified residue, respectively. The 9LCK representative had a separation energy of −161.25 REU and an ipTM of only 0.13. None of the 200 models for 9LP4 contacted a prespecified residue, even at a cutoff of 5.0 Å. In 9WRI, the median number of sites contacted rose from 11/15 to 13/15, and the number of models with zero contacts fell from 14 to 2 (Table 1).

### 3.7 In 9WRI, the N-terminus shifted most and the score fell most at position 5

The 9WRI model with the lowest R2 separation energy contacted only one prespecified site. The descendant selected by clustering (Section 2.7), DLGEFLDLSAS, ranked second and contacted 13 sites. Its parent, AEEFALDLSLS, contacted 12. The sequences differed at positions 1–5 and 10. Selection by composite score for Figure 7G yielded a different peptide, ADPNLLDLSAP.

The 15 receptor pocket Cα atoms aligned with an RMSD of 0.35 Å. Peptide Cα RMSDs were 5.26, 0.34, and 1.32 Å for positions 1–3, 4–9, and 10–11, respectively. The two models shared 28 cross-chain contacts. The descendant lost four contacts and gained eight, including four at positions 1–3, three at position 5, and one at position 11.

### 3.8 N-terminal rearrangement coincided with opposing changes in local scores

In the parent, Ala1 and Glu2 both contacted Met20. In the descendant, Asp1 retained contact with Met20 and gained contacts with Pro21 and Lys24. The pair score between position 1 and Lys24 fell from −0.013 to −1.256 REU. The closest atoms were a carboxylate oxygen of Asp1 and a side-chain carbon of Lys24 (3.42 Å). The same oxygen was 5.82 Å from the terminal nitrogen of Lys24, too far to support a salt bridge in this conformation.

The minimum distance between position 2 and Met20 increased from 4.11 to 5.34 Å, and the pair score rose by 1.037 REU. Position 3 shifted toward Met20 and Lys24. The Gly3 backbone came within 3.60 and 3.99 Å of these residues, respectively, and the corresponding pair scores fell by 0.825 and 0.574 REU. The increase at position 2 partly offset the decreases at positions 1 and 3 (Figure 8B–D).

**Figure 8.**
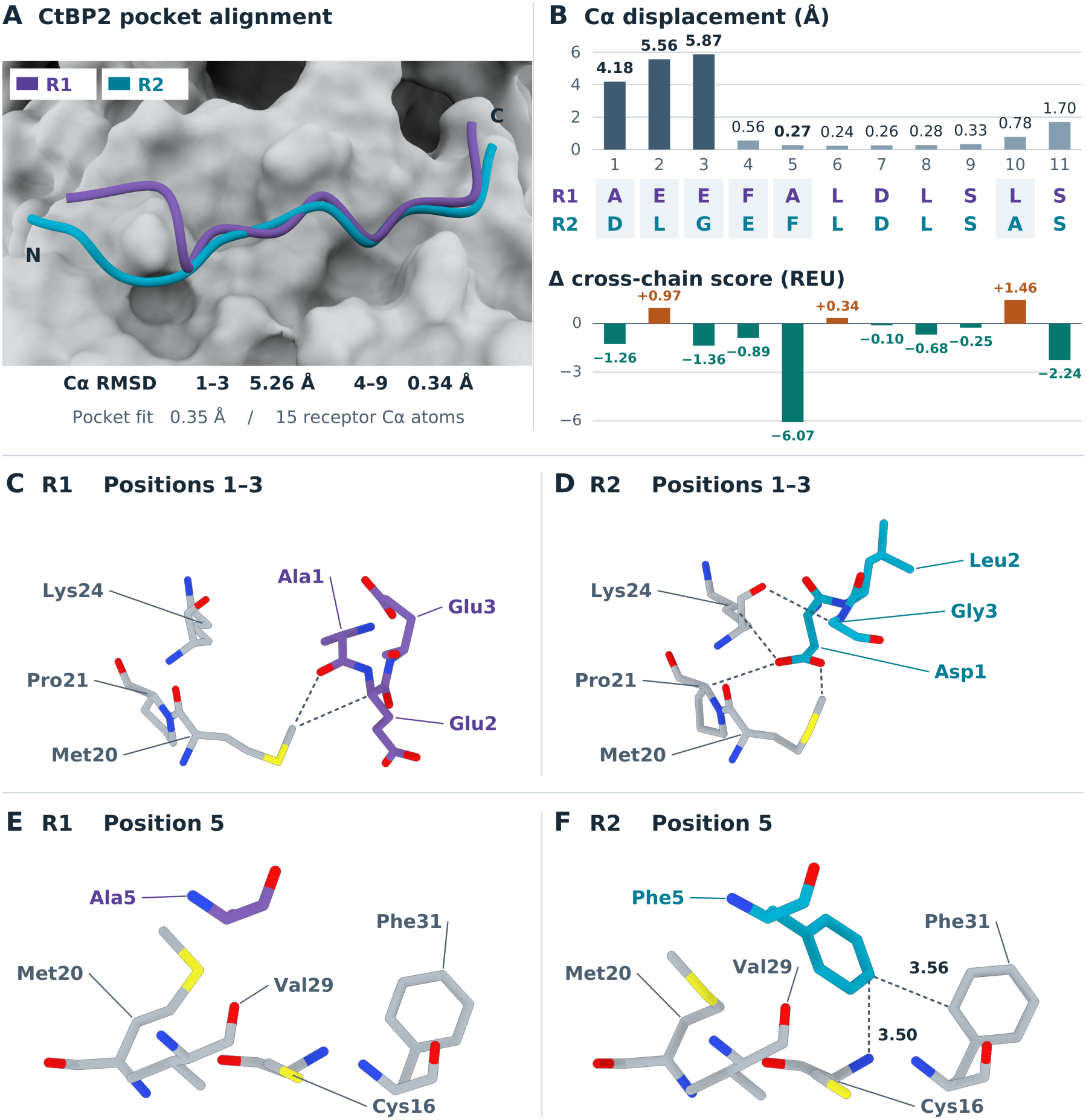
Backbone positions and cross-chain scores in the CtBP2 pocket. (A) The R1 parent (purple) and R2 descendant (cyan) are shown on the R2 receptor surface (gray). (B) Each column represents one peptide position. The upper plot shows Cα distances after pocket alignment. Shading marks sequence differences. The lower plot shows the change in score against the entire receptor at each position. Green indicates a decrease and orange an increase. (C, D) Positions 1–3. (E, F) Position 5. Each pair uses the same view and scale. Gray dashed lines mark selected heavy-atom contacts and do not imply hydrogen bonding. Distances are in Å. Receptor numbering follows model chain B.

Positions 1–3 made two contacts in R1 and five in R2. Their combined score fell from −1.619 to −3.269 REU. A 4.723 REU increase in the solvation term nearly offset the 4.950 REU decrease in the attractive van der Waals term. The electrostatic term decreased by 1.641 REU, largely at position 1. Including repulsion and the remaining terms gave a net decrease of 1.650 REU. Cross-chain hydrogen-bond terms were zero at all three positions (Table 4).

**Table 4.**
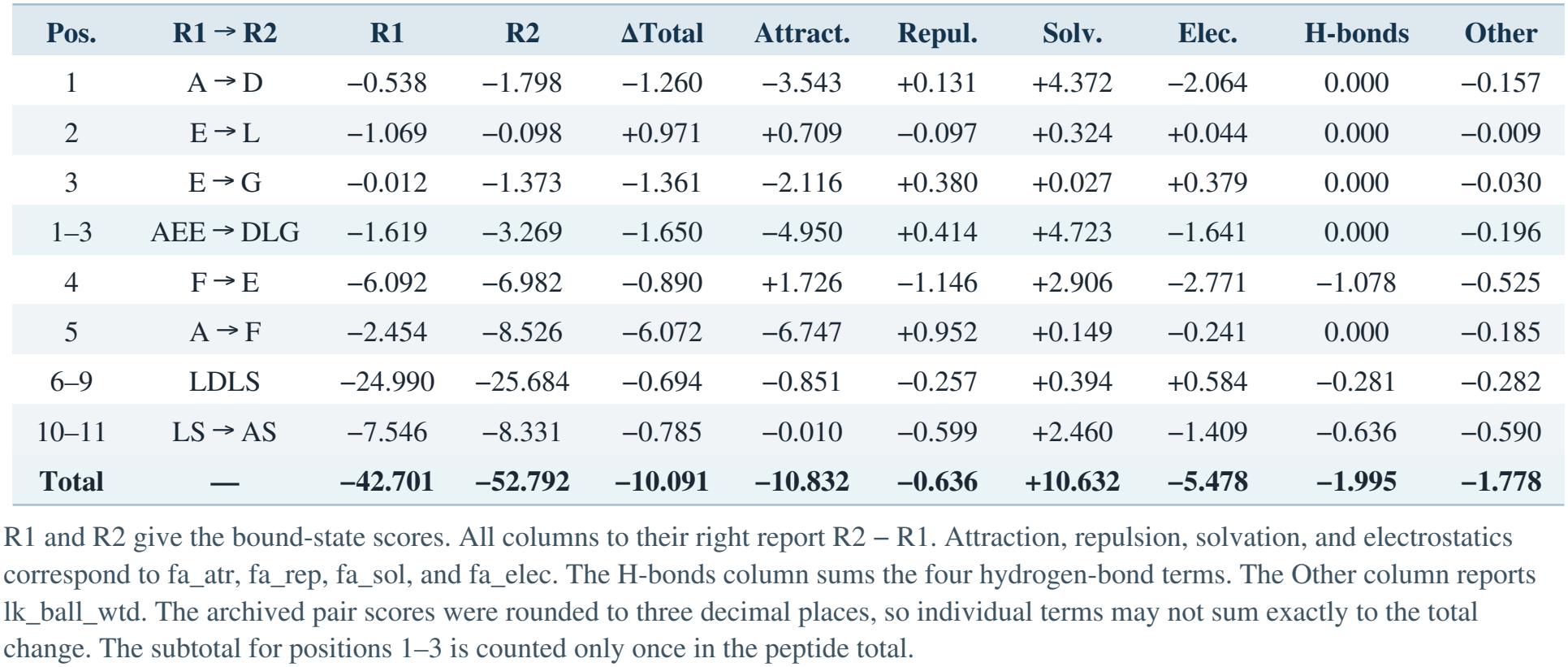
Bound-state cross-chain scores and changes in individual terms by peptide position in Figure 8 (REU)

### 3.9 Position 5 gained contacts and had the largest rise in van der Waals attraction

The Cα atoms at position 5 were 0.27 Å apart after alignment. Ala5 and Phe5 both contacted Met20 and Val29. The aromatic ring of Phe5 extended toward Cys16 and Phe31. The minimum distances to these residues decreased from 5.57 to 3.50 Å and from 6.01 to 3.56 Å, respectively (Figure 8E,F). Phe5 also came within 4.29 Å of Asp15. The pair scores for Cys16 and Phe31 fell by 1.591 and 1.170 REU, respectively. Those for Met20 and Val29 fell by 1.046 and 1.112 REU.

Together, these four pair scores decreased by 4.919 REU. At position 5, the attractive van der Waals term fell from −2.340 to −9.087 REU and the repulsive term rose from 0.926 to 1.878 REU. Cross-chain hydrogen-bond terms were zero in both rounds. Summing all terms over all receptor residues gave a decrease of 6.072 REU at position 5.

In the 9WRI crystal structure, G9a Ala887 contacts CtBP2 residues Cys44, Met48, Val57, and Phe59 [12], corresponding to positions 16, 20, 29, and 31 in the models. Ala5 contacted two of these residues and Phe5 contacted all four. The Cα distance from position 5 to Ala887 was 2.11 Å in R1 and 2.33 Å in R2. Position 5 thus contacted more residues even though its Cα was slightly farther from the crystal reference.

### 3.10 The Glu4–Thr28 hydrogen bond alone did not predict the score at position 4

In both selected models, the backbone carbonyl oxygen of residue 4 (Phe4 in R1 and Glu4 in R2) met the hydrogen-bond criteria with the Val29 backbone N–H. The N…O distances were 3.18 and 3.21 Å, the N–H…O angles were 154.2° and 169.7°, and the backbone hydrogen-bond terms were −0.696 and −0.977 REU, respectively. Position 4 also contacted Thr28 in both rounds. In R1, the nearest atoms were the Phe4 backbone oxygen and Thr28 methyl carbon (3.59 Å). This pair cannot form a conventional hydrogen bond. In R2, the Thr28 hydroxyl and Glu4 carboxylate met the hydrogen-bond criteria, with an O…O distance of 2.75 Å and an O–H…O angle of 166.7° (Figure S1A,B).

The pair score between position 4 and Thr28 fell from −1.733 to −4.620 REU. This decrease of 2.887 REU included a change in the side-chain hydrogen-bond term from 0 to −0.797 REU. Pair scores with Lys24 and Met20 rose by 1.414 and 0.932 REU, respectively, limiting the net decrease across all partners to 0.890 REU. Eight of the 11 models of the descendant sequence met the side-chain hydrogen-bond criteria. Two of these, ranked third and 27th by separation energy, scored −6.006 and −5.809 REU at position 4. Both scores exceeded the parent score of −6.092 REU (Figure S1C).

### 3.11 All 11 models of the descendant sequence scored lower at position 5

Positions 1–3 made 0–8 contacts across the 11 R2 models. Changing the R1 reference reduced the number with a lower score for this segment from 10 to 6. In eight models, Phe5 contacted all four receptor residues that neighbor Ala887 in the crystal. The remaining three models each contacted three of these residues at position 5. All 11 scored lower at position 5 than both R1 models, but only four also had lower separation energies than both references (Table 5).

**Table 5.** Scores for all selected models of the two sequences in Figure 8 (REU)

| **Metric** | **R1 in Fig. 8** | **Other R1** | **R2 median** | **R2 range** | **Below R1 in Fig. 8** | **Below other R1** |
|---|---|---|---|---|---|---|
| Positions 1–3 | −1.619 | −4.585 | −5.236 | −9.628 to 0.002 | 10 / 11 | 6 / 11 |
| Position 4 | −6.092 | −6.115 | −6.183 | −7.717 to −1.401 | 6 / 11 | 6 / 11 |
| Position 5 | −2.454 | −4.157 | −8.172 | −9.341 to −4.318 | 11 / 11 | 11 / 11 |
| Separation energy E | −41.960 | −47.639 | −46.088 | −50.362 to −34.686 | 8 / 11 | 4 / 11 |

The two R1 models came from one AF3 seed and the 11 R2 models from three seeds. The last two columns count R2 models scoring below each R1 reference. Rows 1–3 give bound-state cross-chain scores. Row 4 gives the separation energy of the whole interface.

In the model ranked 91st in R2, Phe5 contacted all four neighbors and scored −8.172 REU. Positions 1–3 made no direct receptor contacts. Its separation energy (−34.686 REU) exceeded that of the selected parent.

The selected descendant had a separation energy 8.402 REU below that of its parent (Table 6). The parent’s 67 selected descendants represented six sequences and had a median separation energy of −39.517 REU. Only 19 scored lower than the parent on both separation energy measures.

**Table 6.**
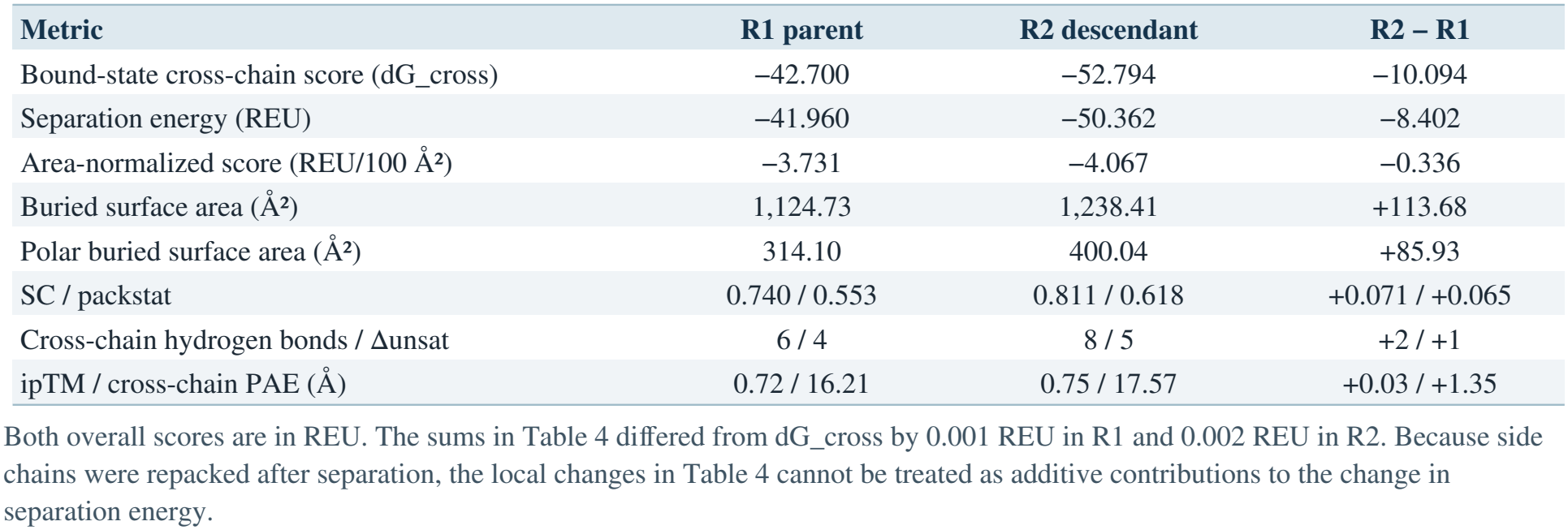
Interface properties of the 9WRI models in Figure 8 after relaxation with the same protocol.

| **Metric** | **R1 parent** | **R2 descendant** | **R2 − R1** |
|---|---|---|---|
| Bound-state cross-chain score (dG_cross) | −42.700 | −52.794 | −10.094 |
| Separation energy (REU) | −41.960 | −50.362 | −8.402 |
| Area-normalized score (REU/100 Å<sup>2</sup>) | −3.731 | −4.067 | −0.336 |
| Buried surface area (Å<sup>2</sup>) | 1,124.73 | 1,238.41 | +113.68 |
| Polar buried surface area (Å<sup>2</sup>) | 314.10 | 400.04 | +85.93 |
| SC / packstat | 0.740 / 0.553 | 0.811 / 0.618 | +0.071 / +0.065 |
| Cross-chain hydrogen bonds / Δunsat | 6 / 4 | 8 / 5 | +2 / +1 |
| ipTM / cross-chain PAE (Å) | 0.72 / 16.21 | 0.75 / 17.57 | +0.03 / +1.35 |

Both overall scores are in REU. The sums in Table 4 differed from dG\_cross by 0.001 REU in R1 and 0.002 REU in R2. Because side chains were repacked after separation, the local changes in Table 4 cannot be treated as additive contributions to the change in separation energy.

## 4 Discussion

### 4.1 Pocket contacts and interface scores address different questions

Three of the eight models selected by composite score made no contact with the intended pocket (Figure 7). A peptide can rank highly by energy and geometry while binding elsewhere on the receptor surface. Counting contacts with prespecified receptor residues provides a direct check on the predicted binding site. For receptors with identical chains, this count depends on how the chains are assigned.

In 9Y0P, separation energy decreased as the buried area increased, with little change in the area-normalized score. In 9WRI, the median buried area increased by only 56 Å^2^, yet the area-normalized score decreased by 0.34 REU/100 Å^2^. This pattern warrants closer examination of contacts at individual positions.

### 4.2 Backbone position, local scores, and binding affinity

In the CtBP2–G9a crystal structure, several backbone hydrogen bonds connect the central segment of the peptide to the receptor [12]. After alignment of the receptor pockets, the backbone RMSD between positions 6–8 of the designed peptide and Trp888–Asp889–Leu890 of G9a was 0.89 Å in R1 and 0.98 Å in R2. The selected parent and all 11 models of the descendant sequence retained backbone hydrogen-bond geometry for Leu6–Val29 and Leu8–Phe31.

Li et al. systematically substituted residues in the peptide PMI and found that the N8A variant bound MDM2 with higher affinity than PMI. The crystal structure revealed no new intermolecular interactions sufficient to explain this increase [16]. By modifying the peptide backbone at individual positions and measuring affinity, Eildal et al. showed that the effect of disrupting a hydrogen bond depended on its position [17]. In 9WRI, the Glu4–Thr28 side-chain hydrogen bond contributed favorably to the pair score. Electrostatic, solvation, and other terms also contributed. The presence of this hydrogen bond alone could not explain the direction of the total score change at position 4.

The sequences in Figure 8 differ at six positions. Among the 200 selected 9WRI models, no control differed from either sequence at position 4 or position 5 alone. Despite the consistently lower scores at position 5, we cannot isolate the effect of replacing Ala5 with Phe5. Sampling and selection influence how often a contact occurs among models of a given sequence. These frequencies cannot establish contact occupancies in solution [15].

### 4.3 Sensitivity to sample composition and model confidence

In 9LCK, the median separation energy rose from −104.65 to −45.25 REU. This 59.41 REU increase reversed the direction of the mean change across systems. Excluding 9LCK gave mean separation energies of −36.19 and −38.33 REU for R1 and R2, respectively, and area-normalized means of −2.97 and −2.95 REU/100 Å^2^. We retained 9LCK in the primary analysis. Sample sizes and receptor constructs varied across groups. Without a single-round resampling control at the same computational budget, we cannot isolate the effects of backbone reuse, redocking, and sequence changes.

Neither selected 9WRI model met all four AF3 confidence thresholds. Relative to crystallographic CtBP2, the pocket Cα RMSDs were 0.57 Å in R1 and 0.60 Å in R2. Separate fits over all 335 receptor Cα atoms gave RMSDs of 13.19 and 11.68 Å, respectively. The selected descendant had a slightly higher ipTM but also a higher cross-chain PAE. Local agreement cannot establish the reliability of the overall receptor conformation or determine whether a designed peptide competes with native G9a for binding.

## 5 Conclusions

Redocking changed which peptide positions were fixed in the second round. Only 9WRI showed decreases in both separation energy measures regardless of whether we gave equal weight to individual models or to distinct sequences. In the selected CtBP2 lineage, the largest backbone displacement occurred at the N-terminus and the largest local score decrease at position 5. The effect of the additional contacts at position 5 on binding affinity remains unknown.

## Data availability

The crystal reference was obtained from RCSB Protein Data Bank entry <u>9WRI</u>. The supporting files include the number of retained models per system, scores summarized by model and by sequence, parent and redocked position sets, and source files and checksums for representative models. For 9WRI, they also include cross-chain contacts, all residue-pair score terms, local alignments to the crystal structure, and data for models of each selected sequence. The verification scripts read coordinates and scores from the project archive.

## SUPPLEMENTARY MATERIAL

### 9WRI models of the selected sequences and their design lineage

**Figure S1.**
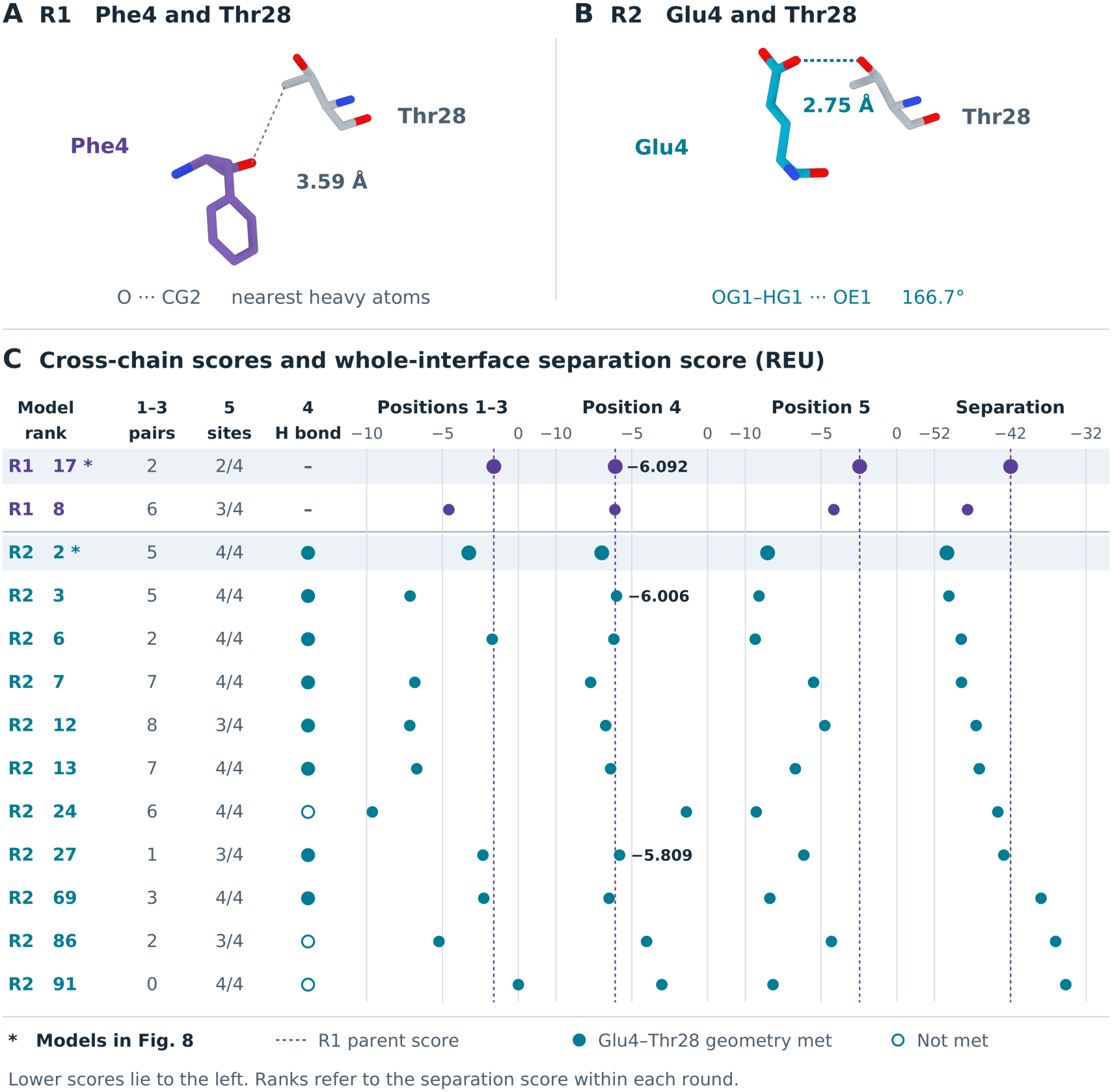
Position 4–Thr28 contacts and scores for the two selected sequences. (A) The gray dashed line connects the Phe4 backbone oxygen and the Thr28 methyl carbon. (B) The blue dashed line connects the Thr28 hydroxyl oxygen and a Glu4 carboxylate oxygen. (C) Each row represents one model, labeled by its separation energy rank within its round. Asterisks mark the models in Figure 8. Column 2 counts cross-chain contacts at positions 1–3. Column 3 counts how many of the four receptor neighbors of Ala887 in the crystal structure contact position 5. In column 4, filled circles indicate that the hydrogen-bond criteria in B were met and open circles indicate that they were not. R1 lacks the corresponding carboxylate. From left to right, the four plots show the combined score for positions 1–3, the scores for positions 4 and 5, and the separation energy of the entire interface. Dashed vertical lines mark the R1 parent scores. Lower scores lie to the left.

Of the 10 R2 models with the lowest separation energies, nine belonged to the largest cluster and represented five sequences. Cluster membership remained unchanged at cutoffs of 0.25 and 0.45. The parent in Figure 8 ranked sixth by the original composite score and 17th by separation energy under the common rescoring protocol. Positions 4, 8, and 11 were fixed during R1 generation. Positions 6, 8, and 10 were designated as hotspots when the parent was selected for reuse. After redocking, the selected branch fixed positions 1, 5, 6, 8, and 11.

The parent before rescoring, the redocked pose, and the selected descendant contacted 13, 15, and 13 prespecified receptor sites, respectively. The peptide Cα RMSD between the original parent and the rescored model was 0.83 Å. Figure 8 and Tables 4–6 use the coordinates from the common rescoring protocol.

